# Pectin-Based Nano/Delivery Systems of a novel 1,2,3-Triazole-Sulfonyl Bis-Compound for dual breast cancer therapy and antimicrobial protection

**DOI:** 10.64898/2026.12.16.774514

**Authors:** Huda R. M. Rashdan, Mohamed Abdelraof, Anna Chiara De Luca, Maria Mangini

**Affiliations:** Chemistry of Natural and Microbial Products Department, Pharmaceutical and Drug Industries Research Institute, National Research Centre, 33 El Buhouth St, Dokki, 12622 Giza, Egypt; Medical Analysis Technology Department, School of Applied Health Sciences, Badr University in Cairo (BUC), Cairo, Egypt; Microbial Chemistry Department, Biotechnology Research Institute, National Research Centre, Cairo, 12622, Dokki, Egypt; Institute of Endotypes in Oncology, Metabolism, and Immunology, National Research Council, Second Unit, Via Pietro Castellino 111, Naples, Italy

**Keywords:** ER-positive breast cancer, Aromatase inhibition, Multifunctional therapeutics, Pectin nanocarriers, Endocrine resistance

## Abstract

Hormone receptor-positive (HR+) breast cancer accounts for most breast cancer cases worldwide, yet treatment resistance and recurrence remain major clinical challenges. Although endocrine therapies, including aromatase inhibitors and estrogen receptor modulators, represent the cornerstone of HR+ breast cancer treatment, their long-term efficacy is limited by acquired resistance, single-target estrogen deprivation, and activation of alternative tumor survival pathways. In parallel, while triazole- and sulfonyl-based compounds have generated promising anticancer and antimicrobial candidates, mono-functional scaffolds often suffer from limited aqueous dispersion, suboptimal bioavailability, and an inability to simultaneously target multiple oncogenic drivers. To address these limitations, we synthesized a novel dual-function compound, 1,1’-(sulfonylbis(4,1-phenylene))bis(4-amino-1H-1,2,3-triazole-5-carbonitrile) (SATC), combining two 1,2,3-triazole moieties with a central sulfonyl-containing aromatic scaffold. SATC was structurally characterized and loaded into biodegradable, biocompatible pectin-based nanostructured scaffolds to improve aqueous dispersion, modulate release kinetics, and assess whether pectin incorporation enhances biological performance. In vitro, SATC inhibited aromatase enzymatic activity, showed no cytotoxicity in non-tumorigenic breast epithelial cells (MCF10A), and selectively inhibited ER-positive MCF7 breast cancer cell proliferation, modulating cell-cycle and estrogen-dependent signaling pathways, inducing apoptosis, and suppressing epithelial-to-mesenchymal transition (EMT) markers, while impairing clonogenic survival, migration, and invasion. The pectin-loaded formulation (P100) enhanced cytotoxicity, suppressed AKT and ERK1/2 phosphorylation, and prolonged its antiproliferative effect. In breast cancer organoid models, SATC and P100 significantly reduced organoid size and altered morphology, indicating effective disruption of tumor architecture. Additionally, SATC and its pectin-based formulations showed potent antibacterial activity with low minimum inhibitory concentration (MIC) values against multidrug-resistant (MDR) pathogens, including methicillin-resistant Staphylococcus aureus (MRSA), Bacillus cereus, and carbapenem-resistant Pseudomonas aeruginosa (CRPA). Combining anticancer efficacy with bactericidal activity against MDR pathogens within a single chemical framework is particularly relevant in oncology, where disease- and treatment-induced immunosuppression, neutropenia, and invasive procedures render patients highly vulnerable to opportunistic infections. These findings highlight SATC-loaded pectin scaffolds as a multifunctional platform combining anticancer and antibacterial activities. Although further preclinical studies are needed to clarify mechanisms of action, safety, and in vivo efficacy, this dual biological profile provides a promising starting point for developing multifunctional therapeutic candidates in oncology.

## 1 Introduction

Breast cancer remains one of the most prevalent and life-threatening malignancies worldwide, particularly among women. According to recent epidemiological data, breast cancer accounts for approximately one-third of all female cancer diagnoses and is the leading cause of cancer-related death in women globally (Siegel et al., 2024). Despite significant advances in therapeutic strategies, including hormone therapy, chemotherapy, and immunotherapy, breast cancer treatment remains challenging due to the heterogeneity of tumor subtypes, the emergence of resistance to conventional therapies, and the high rate of recurrence in aggressive breast cancer cases. Hormone receptor-positive (HR+) breast cancer represents the most common subtype, accounting for approximately 70% of diagnosed cases. Estrogen receptor (ER) signaling plays a crucial role in promoting the proliferation and survival of HR+ breast cancer cells (Harbeck et al., 2019). For this reason, endocrine therapies such as selective estrogen receptor modulators (e.g., tamoxifen) and aromatase inhibitors (e.g., anastrozole, letrozole) have become cornerstones of clinical management (Hanker et al., 2020). However, despite their efficacy, a significant proportion of patients develop acquired or intrinsic resistance, limiting long-term clinical outcomes. Resistance mechanisms often involve alterations in estrogen receptor signaling, upregulation of alternative growth factor pathways, particularly PI3K/AKT/mTOR and MAPK/ERK cascades, along with enhanced cellular plasticity and epithelial-to-mesenchymal transition (EMT), and adaptive mutations that sustain cancer cell proliferation and survival (Bocca et al., 2013; Cipriano et al., 2013). Consequently, there is an urgent need to develop novel therapeutic agents capable of targeting complementary molecular mechanisms involved in tumor progression and potentially improving treatment responses. One promising approach to addressing these challenges is the development of bioactive compounds capable of inhibiting key molecular pathways in breast cancer progression. In this context, triazole derivatives have emerged as potent candidates for drug development due to their broad-spectrum bioactivity, including anticancer, antimicrobial, and anti-inflammatory properties (Huang et al., 2021). Triazoles exhibit the ability to interact with different enzymes and biological targets, often acting as inhibitors of signaling pathways critical for tumor growth and metastasis. Notably, their ability to disrupt estrogen biosynthesis by targeting aromatase enzymes has drawn considerable interest in breast cancer therapy (Maghraby et al., 2023; Rashdan et al., 2024). Indeed, recent literature highlights the continued development of triazole-based inhibitors targeting aromatase alongside key oncogenic kinases and cell-cycle regulators (Sharma et al., 2026). However, clinically established aromatase inhibitors act primarily via single-target estrogen deprivation, which does not prevent the compensatory activation of pro-survival and pro-invasive signaling pathways that drive endocrine resistance, while many experimental triazole candidates still face challenges related to target selectivity and limited aqueous solubility. In parallel, sulfonyl derivatives have also demonstrated significant anticancer potential. Sulfonyl-containing molecules have been identified as promising pharmacological scaffolds for the development of enzyme inhibitors and modulators of signaling pathways associated with cancer cell survival, including PI3K/AKT/mTOR and MAPK pathways. Moreover, sulfonyl derivatives have been shown to modulate cell cycle progression and apoptosis in hormone-dependent cancers while azole–sulfonyl hybrid scaffolds have further demonstrated multi-target anticancer potential (Thirupataiah et al., 2021; Zhao et al., 2024). Despite these promising properties, individual mono-functional scaffolds often lack the ability to simultaneously block hormone-dependent signaling and bypass survival pathways or suffer from suboptimal physicochemical profiles that restrict their bioavailability. Given these promising biological profiles, the combination of triazole and sulfonyl moieties within a single molecular structure represents an interesting strategy for developing compounds with potentially complementary biological activities capable of overcoming the limitations of single-target agents. Beyond their anticancer potential, both triazole- and sulfonyl-containing scaffolds have also been extensively investigated as antimicrobial agents against clinically relevant pathogens with recent studies also reporting heterocyclic sulfonyl-triazole derivatives possessing combined antibacterial and anticancer activities (Tian et al., 2023; Hazarika et al., 2026). Exploring dual anticancer and antibacterial functionality within a single chemical framework is particularly relevant in oncology: patients with solid tumors frequently experience disease-related immunosuppression, chemotherapy-induced neutropenia, and exposure to invasive medical procedures, rendering them highly susceptible to severe opportunistic infections caused by multidrug-resistant (MDR) bacteria such as methicillin-resistant Staphylococcus aureus (MRSA) and carbapenem-resistant Pseudomonas aeruginosa (Abdulhak et al., 2025; Lasagna et al., 2025; Ntim et al., 2025). Therefore, developing a bioactive candidate that combines anti-tumor efficacy with potent bactericidal activity against MDR pathogens addresses two distinct yet clinically interconnected challenges in cancer management. In this study, we synthesized a new bioactive compound incorporating both sulfonyl and triazole moieties, named 1,1’-(sulfonylbis(4,1-phenylene))bis(4-amino-1H-1,2,3-triazole-5-carbonitrile) (SATC). This compound was designed to investigate the modulation of aromatase activity and its potential effects on estrogen-dependent breast cancer progression while simultaneously targeting downstream survival and metastatic pathways. By inhibiting aromatase, SATC may reduce estrogen biosynthesis and, consequently, the proliferation of ER-positive breast cancer cells, while its dual pharmacophore architecture was conceived to promote apoptosis and suppress cell motility and invasion. With the aim of exploring a suitable delivery strategy for SATC, we selected pectin as a biodegradable polymeric matrix for its incorporation. The incorporation of SATC into a pectin-based delivery system was designed to address some of the formulation challenges commonly associated with the administration of newly synthesized bioactive compounds, such as poor aqueous dispersion, rapid clearance, and limited sustained exposure. Although SATC showed promising biological activity, its physicochemical properties may affect its dispersion and availability in aqueous biological environments. Pectin was therefore selected as a hydrophilic, biodegradable polysaccharide matrix that can act as a carrier for the compound (Kedir et al., 2022). Its polymeric structure and functional groups, particularly hydroxyl and carboxyl groups, may facilitate interactions with the incorporated molecule and support its retention within the polymeric matrix. In addition, the formation of pectin-based nanostructured particles may improve the handling and dispersion of SATC and offers the possibility of modulating its release, potentially influencing the duration of exposure to the biological environment and enhancing therapeutic delivery in cancer models (Prajapati et al., 2025; Rajabzadeh-Khosroshahi et al., 2025; Dixit and Moorthy, 2026). Importantly, incorporating SATC into pectin also provides an opportunity to investigate whether the carrier affects its biological profile, including both anticancer and antibacterial activity. The newly synthesized compound SATC, and its pectin-containing formulation (P100) were physicochemically characterized. Following the evaluation of its in vitro aromatase inhibitory activity, their anticancer activity was evaluated in non-tumorigenic breast epithelial cells and hormone-responsive breast cancer cell lines, as well as in a three-dimensional breast cancer organoid model, assessing cell viability, apoptosis-related, cell-cycle, and EMT-associated molecular markers, clonogenic potential, migration, invasion, and organoid growth and morphology. In addition, to gain further insight into the molecular mechanisms underlying the observed biological effects, we investigated the modulation of key intracellular signaling pathways involved in cancer cell survival and proliferation, particularly PI3K/AKT and MAPK/ERK, by evaluating p-AKT and p-ERK1/2 protein levels. Notably, the P100 formulation showed a more pronounced and prolonged anticancer effect than free SATC in several experimental settings, suggesting that incorporation into the pectin matrix may influence and enhance the anticancer activity of the compound. In parallel, the antibacterial activity of SATC and the pectin-based formulations (P100, P150, and P200) was investigated against selected multidrug-resistant bacterial pathogens, including methicillin-resistant Staphylococcus aureus (MRSA), Bacillus cereus, and carbapenem-resistant Pseudomonas aeruginosa (CRPA), using agar diffusion and minimum inhibitory concentration assays. These experiments allowed us to compare the antibacterial activity of free SATC with that of the different pectin-based formulations and to assess whether incorporation into the polymeric matrix affected its inhibitory activity. Overall, our findings provide an integrated assessment of the anticancer and antibacterial properties of SATC and highlight the potential of pectin-based formulations, particularly P100, as a strategy to modulate its biological activity.

## 2 Materials and Methods

### 2.1 Chemistry

Synthetic procedures of 1,1’-(sulfonylbis(4,1-phenylene))bis(4-amino-1H-1,2,3-triazole-5-carbonitrile) 4(SATC). 1-(4-azidophenylsulfonyl)-4-azidobenzene (3) (3 gm , 10 mmol) was condensed with malononitrile (1.32 gm, 20 mmol) in refluxing ethanol in the presence of sodium ethoxide for 6 h till the reaction was completed. The uniform dispersion was evaporated under vacuum using rotatory evaporator until crystals were formed and then washed with ethanol several times and recrystallized with etanol to afford the desided molecule 1,1’-(sulfonylbis(4,1-phenylene))bis(4-amino-1H-1,2,3-triazole-5-carbonitrile) (4) (SATC) as beige crystals, Yield: 85%, m.p.: 223-225oC. FT-IR (KBr, cm-1): v 3347 (NH2), 2220 (CN), 1620 (C=C), 1590 (C=N); 1H-NMR (DMSO-d6): δ 7.47-7.72 (m, 8H, Ar-H), 9.87 (s, 4H, 2NH2) ppm; 13C-NMR (100 MHz, DMSO-d6): δ 112.27 (CN), 112.27-145.66 (Ar-C) ppm.; MS m/z (%): 432 (M+); Elemental Analysis for the molecular formula C18H12N10O2S; Calculated: C, 50.00; H, 2.80; N, 32.39; Found: C, 50.04; H, 2.77; N, 32.35. The successful synthesis of SATC was confirmed by FT-IR, ¹H-NMR, ¹³C-NMR, mass spectrometry, and elemental analysis, which collectively supported the proposed molecular structure.

### 2.2 Preparation of biodegradable drug (SATC) loaded pectin-based scaffolds

Pectin (0.2 g) was dissolved in deionized water (50 mL) and was kept under magnetic stirring for 1h. After that, the selected drug like candidate SATC with three different concentrations (100, 150 and 200 mg) were dissolved in the least amount of DMSO (2-3 mL DMSO). At the end of dissolution, the dissolved drug SATC was drop wisely added to pectin solution while stirring for another 15 min at room temperature. At the end of addition, sodium triopolyphosphate (0.05 g/5 mL H_2_O) was added to the previous solution drop by drop for 10 min and stirring was continued for 2 h at room temperature. Absolute ethanol as precipitating agent (70 mL) was used for the precipitation of pectin that entrapped with SATC. Ultimately, the obtained composite materials were further submitted for centrifugation process to acquire the wet material which was also dried using freeze drier at −80 °C.

### 2.3 Aromatase Enzymatic Activity Assay

An aromatase fluorogenic assay kit (Abcam) was used to evaluate aromatase activity according to the manufacturer protocol. Enzymatic activity was assessed in the presence of DMSO (control) or 10 μM SATC. Fluorescence emission was recorded at 50-s intervals over a 1-h period at 37 °C. Aromatase activity was evaluated by monitoring the increase in fluorescence over time. Enzyme activity was estimated from the slope of the fluorescence-versus-time curves. For each experimental replicate, fluorescence readings were plotted against time, and linear regression analysis was performed over the 10–50 min interval, selected as the common linear region of the fluorescence curves. The slope (m) of each regression line was calculated according to the equation (y = mx + q), where (y) represents fluorescence intensity, (x) represents time, (m) is the slope, and (q) is the intercept. The slope, expressed in relative fluorescence units per minute (RFU/min), was used as an estimate of the reaction rate. The mean slope and standard deviation (SD) were then calculated for each experimental condition. The percentage of aromatase inhibition induced by SATC was calculated relative to the DMSO-treated control using the following equation:

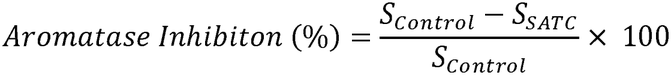

where SControl and SSATC represent the mean fluorescence slopes of the DMSO-treated control and SATC-treated samples, respectively. A lower slope in SATC-treated samples compared with the control was interpreted as a reduction in the rate of fluorescence signal generation, consistent with a potential inhibitory effect on aromatase activity.

### 2.4 Cell Culture

The MCF 10A, MCF7, and T-47D cell lines were obtained from the American Type Culture Collection (ATCC, Manassas, VA, USA). MCF 10A cells were cultured in DMEM/F12 medium supplemented with 5% horse serum, 2 mM L-glutamine, 20 ng/mL epidermal growth factor, 10 µg/mL insulin, 0.5 mg/mL hydrocortisone, and 100 ng/mL cholera toxin. MCF7 cells were maintained in DMEM medium supplemented with 10% fetal bovine serum (FBS) and 2 mM L-glutamine. T-47D cells were grown in RPMI medium with 10% FBS and 2 mM L-glutamine. All cell lines were kept in a humidified incubator at 37 °C with 5% CO□.

### 2.5 MTT Assay

MCF 10A cells were seeded in triplicate in 96-well plates at densities of 8000, 7000, and 6000 cells per well for 24 h, 48 h, and 72 h time points, respectively, in 200 μL of growth medium. MCF7 and T-47D cells were seeded under similar conditions at densities of 10,000, 8000, and 7000 cells per well for the corresponding time points. After 24 hours, the culture medium was replaced with fresh medium containing increasing concentrations (ranging from 0 to 100 μM) of SATC. The plates were then incubated at 37 °C for 24 h, 48 h, and 72 h. Following incubation, 20 μL of MTT solution (5 mg/mL) was added to each well, and cells were cultured for an additional 2 hours. The medium was then discarded, and the resulting formazan crystals were dissolved in DMSO. Optical density (OD) was measured at 470 nm using a Cytation 3 imaging reader (BioTek, Winooski, VT, USA). Cell proliferation rates were determined by comparing treated cells to control cells (treated with DMSO only). Statistical significance was evaluated using Student’s t-test, and IC50 values were calculated using GraphPad Prism 9.0 (GraphPad Software, Inc., La Jolla, CA, USA).

### 2.6 RNA Extraction and Real-Time qPCR

MCF7 cells were seeded in 6-well plates at a density of 300,000 cells per well. After 24 hours, the cells were treated without (DMSO) or with 10 μM of P0, SATC, P100 for an additional 24 hours. Cells were then lysed, and total RNA was extracted using RNeasy isolation kits (Qiagen, Hilden, Germany). Complementary DNA (cDNA) synthesis was carried out using QuantiTect Reverse Transcription kits (Qiagen, Hilden, Germany). Real-time qPCR was performed with the LightCycler® 480 SYBR Green I Master (Roche, Indianapolis, IN, USA) on a LightCycler 480 Instrument II (Roche, Indianapolis, IN, USA). The qPCR protocol included an initial step at 95 °C for 15 minutes, followed by 40 cycles consisting of 95 °C for 10 seconds, 60 °C for 30 seconds, and 72 °C for 30 seconds. Glyceraldehyde-3-phosphate dehydrogenase (GAPDH) served as the housekeeping gene. The mRNA expression levels in treated cells were quantified by calculating the fold change relative to control cells treated with DMSO alone. Statistical significance was determined using Student’s t-test.

### 2.7 Colony-forming unit (CFU) assay

MCF7 cells were seeded in 6-well plates at a density of 5 × 10³ cells per well. The cells were maintained in complete medium supplemented with DMSO (vehicle control) or with 10 μM of P0, SATC, P100 for 7 days changing the media every other day. Following this period, the cells were washed twice with PBS, fixed with 4% paraformaldehyde for 20 minutes, and stained with 0.5% crystal violet for 15 minutes. The stained cells were then rinsed with water and observed under a phase-contrast light microscope. To quantify colony formation, the dye was solubilized in 33% acetic acid, and the optical density was measured at 590 nm using a plate reader. Statistical significance was determined using Student’s t-test.

### 2.8 Wound healing assay

MCF7 were seeded in 12-well plates at a density of 600,000 cells per well. After 18 hours, the cells reached 100 % confluence. A scratch was then introduced in the confluent cell layer using a 10 μL pipette tip. The cultures were subsequently incubated overnight in media supplemented with 0.5% FBS, in the presence of DMSO (vehicle control) or with 10 μM of P0, SATC, P100. Images of the scratch area were captured immediately after wounding (0 h) and after 18 hours of incubation using an inverted Zeiss Axio Observer Z1 widefield microscope equipped with an AxioCam MRm grayscale CCD camera, controlled by ZEN pro software (Zeiss, Oberkochen, Germany). Wound area measurements were performed using ImageJ software (National Institutes of Health, Bethesda, MD, USA), and the percentage of wound closure was calculated with the following equation:

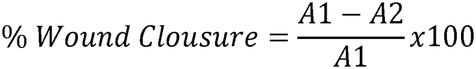

Where A1 represents the initial wound area at 0 h and A2 is the wound area after 18 hours. The percentage of wound closure in compound-treated cells was further normalized to the control condition, where cells were treated with DMSO alone. Statistical significance was evaluated using Student’s t-test.

### 2.9 Cell Invasion assay

Cell invasion assays were conducted using Transwell chambers. Matrigel was diluted to a concentration of 5 mg/ml in serum-free medium and applied to the 8-µm pore-sized polycarbonate membrane filters of the chamber. The coated chambers were incubated at 37 °C for 1 hour to allow the Matrigel to solidify. Subsequently, cells (1 × 10 per well) were treated as specified and seeded into the upper chamber in serum-free medium. Medium containing 10% FBS was added to the lower chamber to act as a chemoattractant. After 16 hours, non-invading cells on the upper membrane surface were carefully removed. Cells that had migrated through the Matrigel and penetrated the membrane were fixed with 4% paraformaldehyde containing Hoechst 33342. The number of invasive cells was quantified by counting cells in ten random fields using a fluorescence microscope. Statistical significance was determined using Student’s t-test.

### 2.10 Breast cancer organoid culture 3D

HCM-CSHL-0655-C50 (ATCC PDM-411™) cells were obtained from ATCC and maintained according to the manufacturer’s instructions. Cells were cultured embedded in ATCC basement membrane in a humidified incubator at 37 °C with 5% CO□. Specifically, 50 µL of 100% ATCC basement membrane was used to embed the cells, which were then seeded in 24-well plates. The following day, the culture medium was replaced with fresh medium containing either DMSO (vehicle control) or 10 μM of P0, SATC, or P100. The medium was refreshed every other day for seven days. At the end of the treatment period, organoid-like structures were counted using a light microscope. Statistical significance was assessed using the student’s t-test.

### 2.11 Antimicrobial Activity and determination of the Minimum Inhibition Concentration (MIC)

The efficiency of the synthesized molecules to represent as bactericidal agent could open a new trend to utilize them in different medicinal industries. In this respect, some MDR bacteria like, Methicillin Resistance *Staphylococcus aureus* (MRSA) and *Bacillus cereus* (Gram-positive bacteria), and *Carbapenem-resistant Pseudomonas aeruginosa* (CRPA, Gram-negative bacteria) was investigated in the presence of the targeted molecules. Bacterial pathogens were kindly derived by Microbiology and Immunology Dep., Faculty of Medicine (Boys), Al-Azhar University. Pre-activation of each bacterial pathogens was carried out using Nutrient broth medium (Codalab, Spain) at 37° for 24 h. under shaking condition. Justification of inoculum size for each bacterial pathogen was also implemented using serial dilution method and accurately quantified by Colony Forming Unite (CFU) to ensure the constant concentration of each bacterial pathogen throughout all performed tests. Screening of the targeted molecules towards the MDR bacterial pathogens was implemented using agar-well diffusion technique according to the CLSI Protocols (Sroor et al., 2024). A fixed concentration of each of compound was used (50 µg/mL) in addition to the standard antibiotic agents. After the incubation period, the observed results of the selected molecules and standard antibacterial agents were measured based on the inhibition zone diameter (mm) around each targeted sample (El-Bendary et al., 2021). Subsequently, the targeted molecules that exhibited a significant antibacterial activity were subjected to determine the Minimum Inhibition Concentration (MIC) value. In this regard, each targeted molecule was prepared in a stock solution and then diluted to obtain a desired concentration of 5-200 µg/ml according to the standard broth microdilution method that recommended by CLSI Protocol (Abdel Reheim et al., 2024). Accordingly, evaluation of the MIC value for each molecule was firstly obtained by the turbidometry method and then confirmed by the CFU method. The determination of the MIC value for each targeted compound was known as the lowest concentration of each sample that yielded a minimum number of colony-forming units (CFU) in compared to the untreated samples (Ibrahim et al., 2024). Accordingly, the survival inhibition percent of the cells was calculated based on the following equation:

1) CFU/mL = bacterial colonies count in plate × Dilution factor /Amount transferred to plate (mL)

Subsequently, the decrease in bacterial growth was determined in a percentage value as follows:

1. Percent reduction = [(bacterial count in control group CFU/mL) − (bacterial count in the presence of targeted molecule CFU/mL)] / (bacterial count in control group CFU/mL) × 100.

The experiment was divided to two groups; the targeted molecules were tested against bacterial pathogens and the bacterial suspension in the absence of targeted molecules. In addition, the MHB mixed with DMSO was served as the control growth samples. All experimental conditions were conducted in triplicate.

## 3 Results and Discussion

## 4 Chemical Synthesis and Structural Characterization of SATC and SATC-Loaded Pectin Scaffolds

Herein, we developed a novel sulfone bis-compound containing 1,2,3-triazole moieties, designated as SATC (**Figure 1A**). Briefly, 4,4’-sulfonyldianiline (dapsone, 1) was reacted with nitrous acid to afford the corresponding diazonium salt intermediate (2), which was subsequently treated with sodium azide to yield the diazide derivative 4,4’-sulfonylbis(azidobenzene) (3). Condensation of 3 with malononitrile in refluxing ethanol in the presence of sodium ethoxide afforded the target molecule, 1,1’-(sulfonylbis(4,1-phenylene))bis(4-amino-1H-1,2,3-triazole-5-carbonitrile) (4, SATC) (**Figure 1A**). The chemical structure of SATC was confirmed by spectroscopic and microanalytical data. Specifically, the ^1^H-NMR spectrum exhibited multiplet signals between 7.47 and 7.72 ppm corresponding to the 8 aromatic protons, along with a singlet at 9.87 ppm attributed to the -NH_2_ protons (**Figure 1B**). Consistently, the ^13^C-NMR spectrum showed a characteristic signal at 112.27 ppm assigned to the nitrile -CN carbons, alongside aromatic carbon resonances spanning from 112.27 to 145.66 ppm (**Figure 1C**). Furthermore, FT-IR spectroscopy confirmed the presence of key functional groups, displaying a sharp absorption band at 2220 cm^-1^ for the -CN stretching and a broad band at 3347 cm^-1^ corresponding to the -NH_2_ groups. To enhance the aqueous solubility, bioavailability, and sustained release profile of SATC, the compound was encapsulated within biodegradable, biocompatible pectin-based scaffolds. Pectin offers ideal physicochemical properties for drug delivery owing to its abundant hydroxyl, carboxyl, amide, and methyl surface functional groups (Kedir et al., 2022; Rajabzadeh-Khosroshahi et al., 2025). Briefly, pectin was dissolved in deionized water under continuous stirring for 1 h, after which SATC (100 mg, dissolved in a minimal volume of DMSO) was added dropwise and stirred for 15 min. Subsequently, sodium tripolyphosphate (STPP) was added dropwise over 10 min as a crosslinking agent, and the mixture was stirred for an additional 2 h at room temperature. The SATC-entrapped pectin composites were precipitated using absolute ethanol, collected by centrifugation, and lyophilized at −80°C. To effectively host therapeutic payloads and support biological interactions, polymeric scaffolds require well-defined porosity, pore interconnectivity, and structural integrity to facilitate nutrient and oxygen mass transport while enabling controlled release and minimizing systemic toxicity. Scanning electron microscopy (SEM) was performed to examine the surface morphology of unloaded pectin scaffolds and scaffolds loaded with increasing concentrations of SATC (100, 150, and 200 mg) (**Figure 1D**). Both unloaded and SATC-loaded matrices displayed a well-preserved, sponge-like lamellar architecture characterized by large, interconnected pores and a high surface area. Transmission electron microscopy (TEM) further revealed a porous internal structure with distinct cavities in the blank pectin particles; upon SATC loading, these cavities appeared as electron-dense dark regions, confirming successful drug encapsulation within the scaffold matrix (**Figure S1**). In addition, energy-dispersive X-ray (EDX) elemental analysis further corroborated drug incorporation (**Figure S2**): while blank pectin scaffolds exhibited characteristic C and O peaks from the polysaccharide backbone alongside Na and P from the STPP crosslinker (**Figure S2A**), SATC-loaded scaffolds displayed distinct N and S signals attributable to the encapsulated SATC molecule (**Figure S2B**).Finally, dynamic light scattering (DLS) and zeta potential measurements (averaged over 14 runs in aqueous dispersion) were conducted to evaluate particle size distribution and colloidal stability (**Figure 1E**). Unloaded pectin scaffold particles exhibited an average hydrodynamic diameter of 693 nm, which increased slightly to 722 nm following SATC incorporation, likely due to partial physical adsorption of SATC onto the nanoparticle surface (**Figure 1E**). Zeta potential analysis revealed strongly negative surface charges of −45.3 mV for the blank pectin scaffolds and −44.6 mV for the SATC-loaded scaffolds (**Figure 1E**). Generally, zeta potential values, which exceed 30 mV (with positive or negative signal) is ideal for a stable colloidal system. However, the zeta value exceeded −30 mv in this study indicates that the as formed pectin-based scaffold with and without drug loading are sterically stable against further aggregation and sedimentation. It was also observed that there was no sign of phase separation, or gravitational separation in both samples (pectin scaffold and SATC loaded pectin scaffolds).

**Figure 1.**
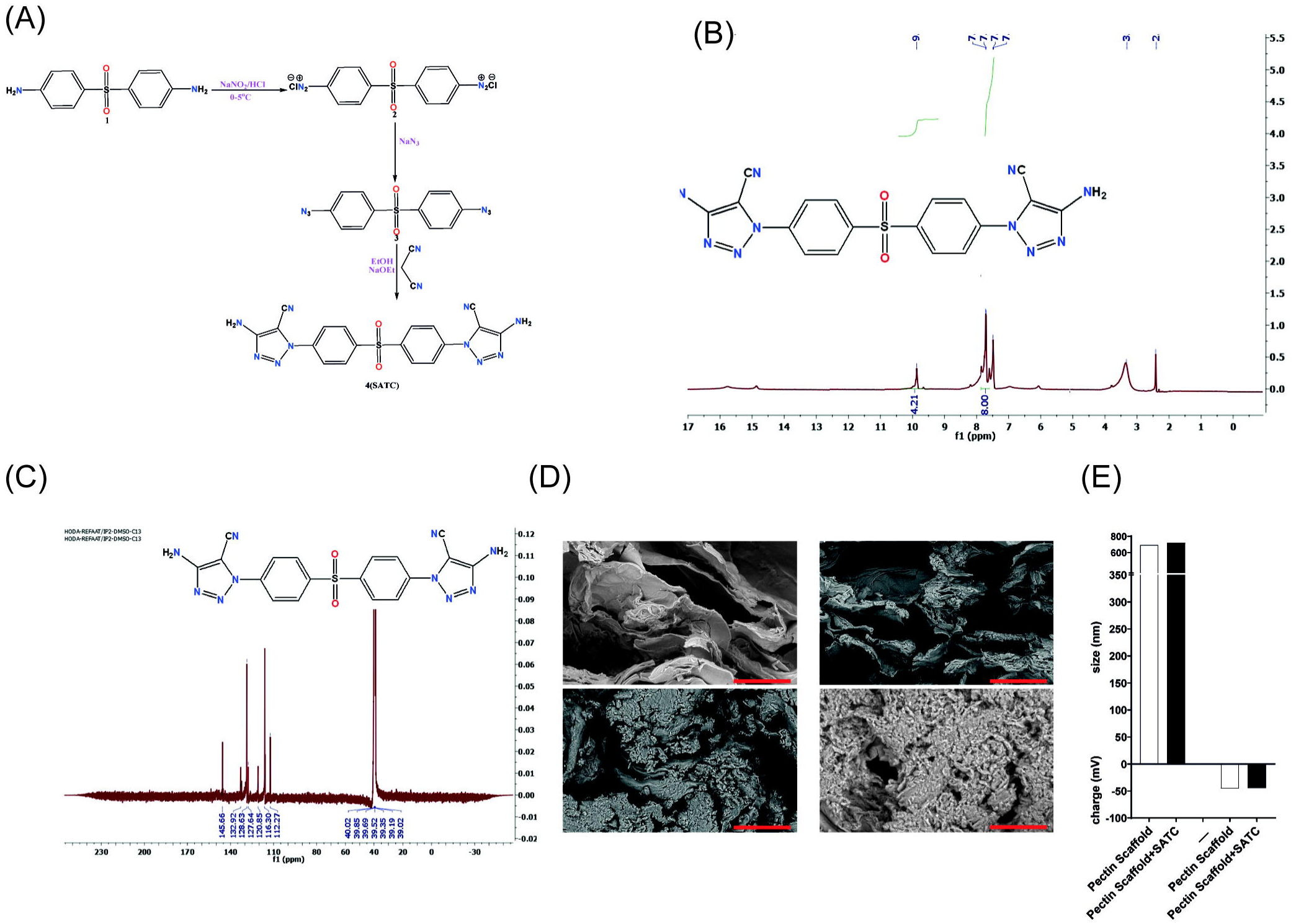
(**A**) Synthetic route for the preparation of 1,1′-(sulfonylbis(4,1-phenylene))bis(4-amino-1H-1,2,3-triazole-5-carbonitrile) (SATC). (**B**) Representative ¹H-NMR spectrum of SATC, showing the aromatic proton signals and the characteristic amino-group signal. (**C**) ¹³C-NMR spectrum of SATC, showing the signals corresponding to the nitrile and aromatic carbon atoms. (**D**) Representative SEM micrographs of the pectin scaffold without SATC (up right). with SATC (100mg) loading, (up left) with SATC (150 mg) loading (down left) with SATC (200 mg) loading (down right). Scale bar is 200 μm. (**E**) Particle size in nm (upper part of the graph) and surface charge in mV (lower part of the graph) measured by DLS of pectin scaffold particles without SATC with SATC.

## 5 Biological evaluation of SATC and pectin-loaded SATC in 2D breast cancer cell lines and 3D tumor organoids

The SATC compound was initially evaluated for its ability to inhibit aromatase activity in vitro. Aromatase activity was measured using a fluorogenic enzymatic assay (see Methods section) in the presence of 10 μM SATC or vehicle (DMSO). To account for differences in baseline fluorescence between experimental conditions, enzyme activity was estimated from the slopes of the fluorescence-versus-time curves over the 10–50 min interval. SATC treatment resulted in an approximately 37% reduction in the fluorescence slope compared with the DMSO-treated control (Figure S3), suggesting an inhibitory effect on aromatase activity. (**Figure S3**). To further evaluate the therapeutic potential of SATC, experiments were conducted to investigate its effects on breast cancer cells. Initially, cell viability was assessed using the MTT assay in non-tumorigenic breast epithelial cells (MCF10A) and two breast cancer cell lines (MCF7 and T-47D). Treatments included the vehicle control (DMSO), pectin alone (P0), SATC, and SATC loaded onto pectin (P100) at concentrations ranging from 0.0001 to 100 μM. Cells were incubated for 24, 48, and 72 hours, and the half-maximal inhibitory concentrations (**IC**_50_) were estimated by nonlinear regression analysis using GraphPad Prism (**Table 1**). No cytotoxic effects were observed in MCF10A cells (**Figure S4A**), whereas SATC exhibited significant cytotoxicity in MCF7 cells. In contrast, T-47D cells showed lower sensitivity to SATC, as reflected by their higher estimated IC_50_ values (**Table 1** and **Figure S4B–C**). It should be noted that some estimated IC_50_ values exceeded the maximum concentration tested (100 µM) and therefore represent extrapolated estimates. Based on the calculated IC_50_ values, MTT assays were conducted at 24, 48, and 72 hours on MCF7 and T-47D breast cancer cells using 10 µM SATC for MCF7 cells and 450 µM SATC for T-47D cells, along with equivalent amounts of P0 (pectin alone) and P100 (SATC-loaded pectin formulation containing 100 mg of SATC). In MCF7 cells, SATC alone reduced cell viability by approximately 30% at 24 and 48 hours, but its effect diminished at 72 hours (Figure 2A). Interestingly, P100 enhanced the action of SATC, reducing cell viability by 50% at 24 and 48 hours, with a sustained effect that continued to lower cell viability even at 72 hours (**Figure 2A**). This suggests that the combination of SATC with pectin increases its therapeutic efficacy in this cell line, potentially due to improved bioavailability or sustained release mechanisms. In contrast, the T-47D cell line exhibited a different response. SATC alone had a significant effect on cell viability, but the addition of P100 did not enhance the action of SATC (**Figure 2A**). Furthermore, the IC_50_ value for SATC in T-47D cells was markedly higher than that in MCF7 cells, indicating lower sensitivity of T-47D cells to this compound (**Table 1).** Considering the observed differences, subsequent functional and molecular experiments were conducted exclusively on MCF7 cells. This decision was based not only on the enhanced therapeutic effect observed with the P100 formulation in MCF7 cells but also on the impracticality of conducting experiments at the high concentrations required to achieve an effect in T-47D cells. The lower sensitivity of T-47D cells to SATC may be attributed to intrinsic differences in cellular characteristics, such as altered drug uptake mechanisms, higher expression of efflux transporters, or differences in metabolic pathways that render these cells less responsive to the compound. Another possible explanation could involve variations in the molecular drivers of these cell lines, with T-47D cells potentially relying on pathways less susceptible to SATC mode of action. These hypotheses warrant further investigation to better understand the differential responses between these cell lines.

**Figure 2.**
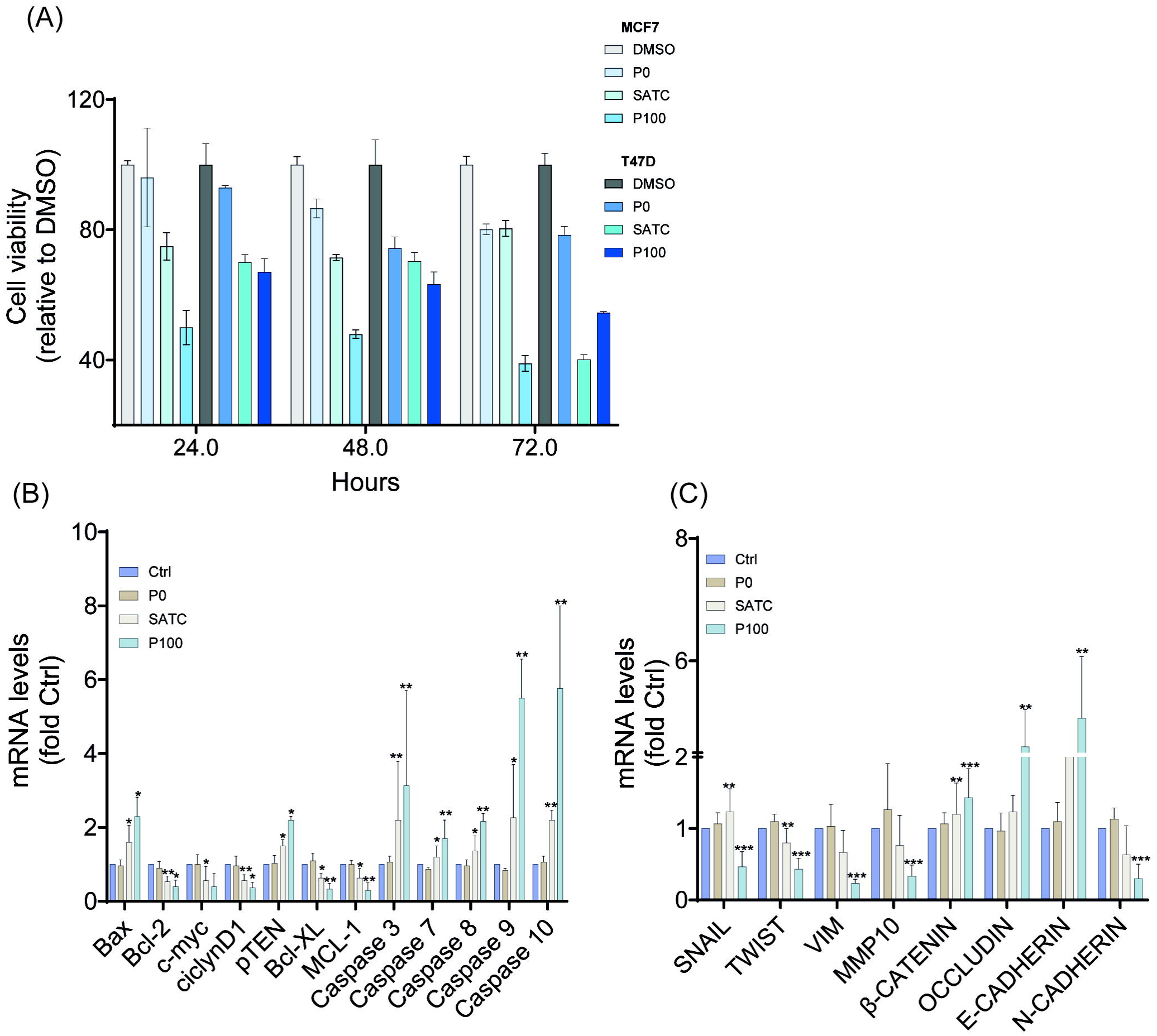
(A) MCF7 and T-47D cells were treated with P0, SATC, and P100 or vehicle (DMSO, Ctrl) for 24, 48, and 72 hours. Cell viability, expressed relative to the DMSO control (Ctrl), was assessed via MTT assay. Drugs were used at 10μM for MCF7 and 450 μM for T-47D. Data are presented as mean ± SD of three independent experiments. **p** < 0.01; \***p** < 0.005 versus Ctrl (Student’s t-test). (**B**) Effects of SATC, P0, and P100 on metastasis-related and proliferation-related genes **(C)** in MCF7 cells. Cells were treated with P0, SATC, and P100 (10 µM) or vehicle (DMSO) for 24 hours. Gene expression levels were quantified by real-time qPCR and normalized to GAPDH expression as the housekeeping gene. Data are shown as mean ± SD of three independent experiments. *p* < 0.05, **p** < 0.01, \***p** < 0.005 versus DMSO (Student’s t-test).

**Table 1.** IC_50_ values of SATC in MCF7 and T-47D cells at 24, 48 and 72 hours (h)

| **Cell type** | **IC<sub>50</sub> 24h** | **IC<sub>50</sub> 48h** | **IC<sub>50</sub> 72h** |
|---|---|---|---|
| **MCF7** | 15 ± 3 μM | 89 ± 5 μM | 131± 8 μM |
| **T-47D** | 500 ± 10 μM | 500 ± 15 μM | 250 ± 9 μM |

To further investigate the molecular effects of SATC and its combination with pectin (P100), real-time PCR experiments were conducted to evaluate the expression of key genes involved in cell cycle regulation, apoptosis, and epithelial-to-mesenchymal transition (EMT). The genes analyzed included Bax, Caspase-3, Caspase-7, Caspase-8, Caspase-9, Caspase-10, Bcl-2, Bcl-xL, Mcl-1, c-Myc, Cyclin D1, PTEN, Snail, Twist, Vimentin, MMP-10, N-Cadherin, E-Cadherin, Occludin, and β-Catenin (**Figure 2B, C**). These genes play critical roles in breast cancer progression by regulating key processes such as uncontrolled cell proliferation, evasion of apoptosis, and enhanced motility and invasiveness. Specifically, pro-apoptotic genes like Bax and caspases initiate apoptotic pathways, while anti-apoptotic genes such as Bcl-2, Bcl-xL, and Mcl-1 inhibit apoptosis and promote cell survival. Dysregulation of c-Myc and cyclin D1 drives unchecked proliferation, whereas pTEN acts as a tumor suppressor by negatively regulating the PI3K/AKT pathway. In the context of EMT, mesenchymal markers and matrix-degrading enzymes like Snail, Twist, Vimentin and MMP-10 promote the transition to a more invasive phenotype, while the loss of epithelial adhesion markers such as E-Cadherin and Occludin disrupts cell-cell adhesion, further facilitating metastasis. SATC treatment significantly modulated the transcription of these genes, increasing the expression of pro-apoptotic genes, such as caspases and Bax, while decreasing the expression of anti-apoptotic genes, including Bcl-2, Bcl-xL, and Mcl-1 (**Figure 2B**). Furthermore, SATC downregulated the transcription of cell cycle-promoting genes such as c-Myc and Cyclin D1, while upregulating PTEN, suggesting its potential to inhibit proliferation and induce cell cycle arrest (**Figure 2B**). In addition, SATC reversed EMT by reducing the expression of mesenchymal markers, including Snail, Twist, and Vimentin, and enhancing the expression of epithelial markers such as E-Cadherin and Occludin (**Figure 2C**). The effects of SATC were further amplified when combined with pectin in the P100 formulation, which enhanced the upregulation of pro-apoptotic genes and the downregulation of anti-apoptotic genes (**Figure 2B**). Similarly, P100 increased the suppression of EMT and invasive markers (including N-cadherin and MMP-10) and the promotion of epithelial markers, indicating a synergistic effect in reducing the metastatic potential of breast cancer cells (**Figure 2C**). These results demonstrate that SATC, particularly in combination with P100, effectively modulates critical molecular pathways involved in breast cancer progression. Based on these findings and the earlier results regarding cell viability, functional experiments were subsequently conducted exclusively on MCF7 cells to further elucidate the therapeutic potential of SATC and P100.

Functional assays were also conducted to further assess the therapeutic potential of SATC and its combination with pectin (P100) in modulating key aspects of cancer cell behavior. The experiments included colony-forming unit (CFU) assays, wound healing assays, and Matrigel invasion assays using Boyden chambers. Each of these assays provides valuable insights into distinct cellular processes critical for cancer progression. The CFU assay measures the ability of single cancer cells to survive, proliferate, and form colonies, which reflects their clonogenic potential and overall tumorigenicity. The wound healing assay evaluates cell motility by quantifying the rate at which cells migrate to close a scratch or wound created on a confluent monolayer, providing an indirect assessment of metastatic potential. The Matrigel invasion assay, conducted using Boyden chambers coated with Matrigel, assesses the invasive capacity of cancer cells to degrade extracellular matrix components and migrate through a barrier, simulating the invasive steps of metastasis. SATC treatment significantly reduced colony formation in the CFU assay, indicating its potential to inhibit the clonogenicity of breast cancer cells. The effect was even more pronounced when SATC was combined with pectin in the P100 formulation, suggesting a synergistic reduction in tumorigenic potential (**Figure 3A, B**). Similar results were observed in the wound healing assay, where SATC significantly impaired the migratory capacity of MCF7 cells, and this inhibitory effect was further enhanced by P100 (**Figure 3C, D**). In the Matrigel invasion assay, SATC-treated cells demonstrated a marked reduction in their ability to invade through the Matrigel matrix, which was further amplified when P100 was used (**Figure 3E**). These findings indicate that SATC, particularly in its P100 formulation, effectively targets multiple hallmarks of cancer by reducing clonogenicity, inhibiting cell migration, and impairing invasive capacity. These functional outcomes align with the molecular data, further supporting the therapeutic potential of SATC and its synergistic action with pectin. To elucidate the underlying signaling mechanisms driving these phenotypic effects, Western blot analysis was performed to assess the activation status of the PI3K/AKT and MAPK/ERK pathways (**Figure 3F**). These proteins were specifically selected as central signaling nodes of the PI3K/AKT and MAPK/ERK cascades, two major oncogenic pathways that govern cell survival, proliferation, motility, and extracellular matrix invasion in breast cancer, and are closely linked to PTEN regulation. Evaluating both their phosphorylated (active) forms (p-AKT and p-ERK 1/2) and total protein levels (pan-AKT and pan-ERK 1/2) allows distinguishing direct inhibition of pathway activation from changes in overall protein abundance. While pectin alone (P0) and SATC produced minimal changes compared to the control, the P100 formulation markedly reduced the phosphorylation levels of both AKT (p-AKT) and ERK 1/2 (p-ERK 1/2), whereas total protein levels (pan-AKT and pan-ERK 1/2) remained largely unchanged relative to the GAPDH loading control (**Figure 3F**). This attenuation of pro-survival and pro-migratory signaling is consistent with the observed upregulation of PTEN and reinforces the enhanced biological activity of the P100 formulation. These findings indicate that SATC, particularly in its P100 formulation, effectively targets multiple hallmarks of cancer by reducing clonogenicity, inhibiting cell migration, and impairing invasive capacity, while suppressing key oncogenic signaling cascades. These functional and biochemical outcomes align with the molecular data, further supporting the therapeutic potential of SATC and its more powerful action with pectin. Finally, experiments were conducted using organoids, specifically the PDM-411 model, to evaluate the effects of SATC and its combination with pectin (P100) in a more physiologically relevant 3D context. Organoids are three-dimensional structures derived from stem cells or cancer cells that recapitulate key architectural and functional aspects of tissues or tumors in vivo. They are increasingly recognized as powerful tools for cancer research due to their ability to mimic the complexity of tumor microenvironments, including cell-cell and cell-matrix interactions, which are not adequately represented in traditional 2D cell culture systems. Using organoids allows for a more accurate assessment of a therapeutic compounds efficacy and its impact on tumor biology. The results showed that SATC significantly reduced the number and size of organoids formed by PDM-411 cells, indicating an inhibition of cell proliferation and growth capacity in the 3D environment (**Figure 4A and B**). Interestingly, the P100 formulation not only reduced the number of organoids but also affected their morphology, leading to the formation of irregularly shaped structures instead of the typical spherical organoids (**Figure 4**). This suggests that P100 not only inhibits cell proliferation but may also disrupt the structural organization and integrity of the organoids. These findings provide critical insights into the potential mechanisms of SATC and P100. The reduction in organoid size and number observed with SATC treatment supports its role in inhibiting tumor growth, while the altered morphology induced by P100 suggests additional effects on cell adhesion and structural organization, potentially mediated by changes in extracellular matrix interactions or cell signaling pathways. The more pronounced effects of P100 may be attributed to the synergistic action of SATC and pectin, which appears to enhance the disruption of tumor architecture. In the context of cancer treatment, these results are particularly promising, as they demonstrate that SATC and P100 not only inhibit cell growth but also impair the structural and functional integrity of tumor-like structures in a 3D model. Taken together, the convergence of enzymatic aromatase inhibition, selective cytotoxicity, transcriptional reprogramming of apoptotic and EMT markers, suppression of AKT/ERK signaling, and disruption of 3D organoid architecture establishes pectin-loaded SATC (P100) as a promising multi-targeted therapeutic candidate for hormone-responsive breast cancer, providing a strong rationale for future preclinical in vivo validation.

**Figure 3.**
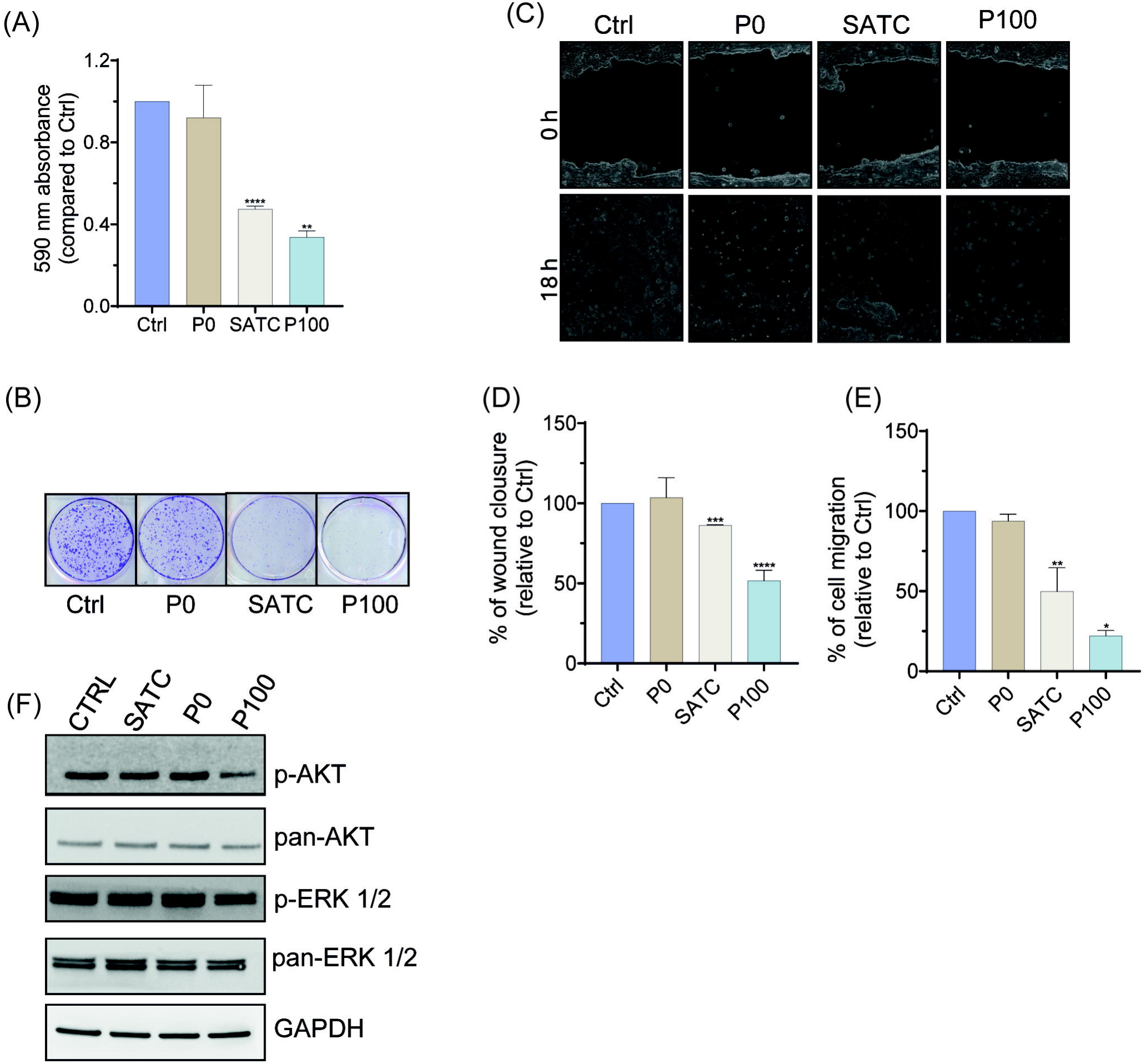
(A) Effect of SATC, P0, and P100 on colony formation. MCF7 cells were plated at low density and cultured without (DMSO) or with 10 µM SATC, P0, or P100. Cells were maintained under these conditions for 7 days, with media replaced every other day. Colonies were then fixed, stained with crystal violet, dissolved in acetic acid, and absorbance was measured at 590 nm using a plate reader. Data are presented as mean ± SD of three independent experiments. *p* < 0.05, **p** < 0.01, \***p** < 0.005 versus DMSO (Student’s t-test). **(B)** Representative images of colony formation under DMSO, P0, SATC, and P100 treatments. **(C, D)** Effect of SATC, P0, and P100 on MCF7 cell migration assessed through wound-healing assays. **(E)** Effect of SATC, P0, and P100 on MCF7 cell invasion using Boyden chamber assays to evaluate their ability to inhibit matrix degradation. Assays were performed under treatments with 10 µM P0, SATC, P100, or DMSO (Ctrl). Data are presented as mean ± SD of three independent experiments. *p* < 0.05, **p** < 0.01, \***p** < 0.005 versus DMSO (Student’s t-test). (**F**) Representative Western blot analysis showing the protein expression and phosphorylation levels of AKT (p-AKT and pan-AKT) and ERK 1/2 (p-ERK 1/2 and pan-ERK 1/2) in MCF7 cells treated with vehicle control (CTRL), SATC, pectin alone (P0), or SATC-loaded pectin (P100). GAPDH was used as an internal loading control.

**Figure 4.**
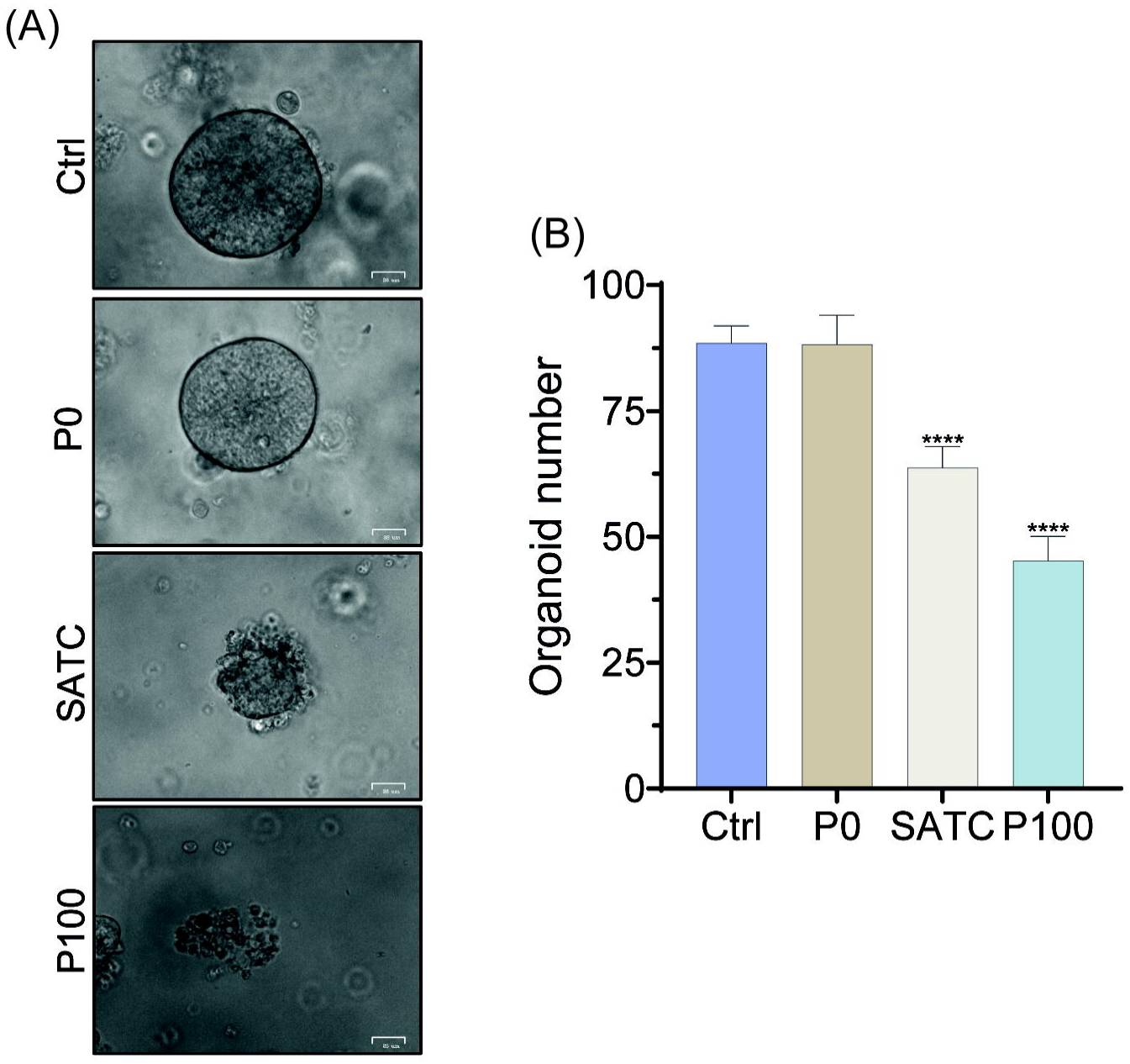
(A) Representative images of PDM-411 cell-derived organoids grown for 7 days in the presence of DMSO (CTRL), P0, SATC, and P100 (10 µM). (B) Quantification of PDM-411 cell-derived organoids under the same conditions. Data are presented as mean ± SD of three independent experiments. p < 0.05, p < 0.01, *p < 0.005 versus DMSO (Student’s t-test).

### 3.3 Antibacterial evaluation of SATC and pectin-based formulations against multidrug-resistant bacterial pathogens

The rapid spread of multidrug-resistant (MDR) bacterial pathogens, such as methicillin-resistant Staphylococcus aureus (MRSA) and carbapenem-resistant Pseudomonas aeruginosa (CRPA), which are readily transmitted among immunocompromised patients and cause high morbidity and mortality, represents a major challenge in clinical medicine (Abdulhak et al., 2025; Gallardo-Pineda et al., 2026). β-lactam-resistant bacteria are among the most clinically challenging MDR phenotypes, limiting the efficacy of classical β-lactam antibiotics such as cephalosporins and penicillins. Therefore, there is an urgent need to develop new active agents capable of rapidly and efficiently eradicating MDR pathogens. Building upon our characterization of SATC and pectin-based formulations in breast cancer models, we also investigated the antibacterial effects of SATC and the as-prepared pectin-based formulations P0, P100, P150, and P200 against three MDR pathogens: MRSA, Bacillus cereus, and CRPA. Antibiotic susceptibility testing indicated resistance or low susceptibility to classical β-lactam antibiotics, particularly cephalosporins (cephradine) and aminopenicillins (ampicillin), as well as erythromycin and polymyxin B under our test conditions, whereas ciprofloxacin showed consistent activity across all tested bacterial pathogens. Accordingly, the antibacterial potential of SATC and the pectin-based formulations was initially evaluated using a standard agar well diffusion assay (50 µg/mL for test samples vs. 20 µg/mL for reference antibiotics; Table 2). As shown in **Table 2**, SATC and P150 produced the largest inhibition zones against CRPA (7.0 ± 0.9 mm and 8.0 ± 1.1 mm, respectively), while SATC showed the largest inhibition zone against B. cereus (8 ± 1 mm) and MRSA (6.0 ± 0.2 mm), exceeding the inhibition zones observed for ciprofloxacin under these assay conditions. Overall, these findings support the potential of SATC and selected pectin-based formulations to suppress the growth of these MDR bacterial pathogens. Minimum Inhibitory Concentration (MIC) values were subsequently determined by broth microdilution (**Table 3**). Against CRPA, SATC exhibited the lowest MIC (5.00 ± 0.15 µg/mL), lower than that of ciprofloxacin (9 ± 2 µg/mL) and lower than those of P0 (9.2 ± 1.2 µg/mL), P200 (10 ± 2 µg/mL), P150 (10.6 ± 1.2 µg/mL), and P100 (12.0 ± 0.3 µg/mL). High potency at lower concentrations was also observed against Staphylococcus aureus MRSA, particularly for SATC (8 ± 2 µg/mL) followed by P150 (9 ± 2 µg/mL), though higher than ciprofloxacin (4.5 ± 1.1 µg/mL). In addition, selected formulations showed notable activity at lower MIC values against Bacillus cereus, most notably SATC (4.0 ± 1.2 µg/mL) and P200 (9.1 ± 1.9 µg/mL), compared with 3.11 ± 0.18 µg/mL for ciprofloxacin. Collectively, the ability of these SATC- and pectin-based formulations to inhibit MDR bacterial growth at comparatively low MIC values highlights their potential utility as leads for further pharmaceutical development. In this respect, several reports corroborate our findings regarding the antibacterial potential of sulfone- and triazole-containing compounds (Tian et al., 2023). Specifically, sulfone derivatives evaluated against MRSA demonstrated potent antibacterial activity with low MIC values (Vorasin et al., 2022), while sulfone scaffolds incorporating triazole rings have also shown broad-spectrum antibacterial efficacy against resistant Gram-positive and Gram-negative pathogens (Hazarika et al., 2026). Although ciprofloxacin displayed lower MIC values against MRSA and Bacillus cereus, SATC showed a lower MIC than ciprofloxacin against CRPA. This pathogen-dependent antibacterial profile highlights the potential of SATC as a promising candidate for further development against selected multidrug-resistant bacterial pathogens.

**Table 2.** Antibacterial activity of the targeted molecules using agar-well diffusion.

| Compound<br>Code | Inhibition Zone (mm) |  |  |
|  | ***Staphylococcus aureus* MRSA** | ***Bacillus cereus*** | ***Pseudomonas aeruginosa* CRPA** |
|---|---|---|---|
| **P0** | 3,0±0.9 | 2,00±0.18 | 4±1 |
| **SATC** | 6,0±0.2 | 8±1 | 7,0±0.9 |
| **P100** | 4,00±0.11 | 3±1 | 5,0±0.7 |
| **P150** | 5,0±0.2 | 3,00±0.15 | 8,0±1.1 |
| **P200** | 3,0±0.5 | 5,0±0.9 | 5,00±0.17 |
| **Ciprofloxacin<sup>a</sup>** | 5,0±1.2 | 6,0±0.3 | 5±1 |
| **Cephradine** | ND<sup>b</sup> | ND | ND |
| **Ampicillin** | ND | ND | ND |
| **Polymexin B** | ND | 2,00±0.11 | 4,00±1.03 |
| **Erythromycin** | ND | 3,0±0.4 | ND |
| **Kanamycin** | 3,0±0.3 | 3,0±0.5 | ND |

<sup>a</sup> Kanamycin, Ciprofloxacin, Ampicillin, Polymexine B, Erythromycine and Cephradine were used as standard antibacterial agents at 20 µg/mL,<sup>b</sup> ND: not detected.

**Table 3.** Minimum inhibitory concentration (MIC) of the potent targeted molecules.

| **Sample No.** | **Minimum Inhibitory Concentration (MIC, µg/mL)** |  |  |
|  | ***Staphylococcus aureus* MRSA** | ***Bacillus cereus*** | ***Pseudomonas aeruginosa* CRPA** |
|---|---|---|---|
| **P0** | 19,5±0.7 | 33±2 | 9,2±1.2 |
| **SATC** | 8±2 | 4,0±1.2 | 5,00±0.15 |
| **P100** | 21±2 | 18,8±1.1 | 12,0±0.3 |
| **P150** | 9±2 | 12±3 | 10,6±1.2 |
| **P200** | 19±3 | 9,1±1.9 | 10±2 |
| **Ciprofloxacin** | 4,5±1.1 | 3,11±0.18 | 9±2 |
| **Cephradine** | > 100 | > 100 | > 100 |
| **Ampicillin** | > 100 | > 100 | > 100 |
| **Polymexin B** | > 100 | 75±4 | 38±5 |
| **Kanamycin** | 42±4 | 16±3 | > 100 |
| **Erythromycin** | > 100 | 22±3 | 77±4 |

## 6 Conclusion

In this study, we successfully synthesized and structurally characterized a novel sulfone bis-compound bearing 1,2,3-triazole rings (SATC) and incorporated it into porous, colloidally stable pectin-based scaffolds to investigate how polymer-based formulation affects its biological profile. A key aspect of this work is the parallel evaluation of SATC for both anticancer and antibacterial activities, exploring whether a single chemical scaffold can address two distinct challenges relevant to oncology. In hormone-responsive breast cancer models, SATC exhibited moderate in vitro aromatase inhibitory activity (∼40% at 10 μM) and selective cytotoxicity toward MCF7 cells without affecting non-tumorigenic MCF10A cells. Its incorporation into pectin (P100) further enhanced and prolonged growth suppression in MCF7 cells, promoted pro-apoptotic and anti-EMT transcriptional changes, including PTEN upregulation, attenuated p-AKT and p-ERK1/2 signaling, and disrupted the three-dimensional architecture and number of PDM-411 tumor organoids. These findings indicate that SATC, particularly when combined with pectin in P100, can modulate multiple processes associated with breast cancer cell behavior in vitro, extending beyond aromatase inhibition alone. Alongside its anticancer effects, SATC and selected pectin formulations demonstrated antibacterial activity against multidrug-resistant pathogens, including MRSA, Pseudomonas aeruginosa CRPA, and Bacillus cereus, which showed resistance to classical β-lactam antibiotics such as ampicillin and cephradine under our test conditions. While SATC did not surpass ciprofloxacin in MIC values, its activity against MDR strains, together with the growth-inhibitory effects observed in breast cancer models, is relevant in an oncological context, where immunocompromised patients face a high risk of difficult-to-treat bacterial infections that can complicate clinical care (Lasagna et al., 2025; Gallardo-Pineda et al., 2026). Although these two activities likely involve distinct molecular targets and mechanisms rather than a shared pathway, evaluating them together provides a useful starting point for designing multifunctional candidates. Furthermore, the differences observed across pectin formulations (such as P100 in breast cancer models and P150/P200 in antibacterial assays) suggest that matrix composition and drug loading influence biological performance in a context-dependent manner. Overall, this study presents an initial characterization of SATC and pectin-based scaffolds as candidates combining anti-proliferative effects in breast cancer models with antibacterial activity against MDR pathogens. Future studies clarifying the exact mechanisms of action, formulation stability, safety, and in vivo efficacy will be essential to determine whether this dual profile can be translated into practical therapeutic applications.

## 9 Author Contributions

HRMR: Conceptualization, Methodology, Writing – original draft. MA: Methodology, Writing – original draft. ACDL: Funding acquisition, Supervision, Writing – review & editing. MM: Conceptualization, Methodology, Writing – original draft, Writing – review & editing, Validation, Visualization.

All authors contributed to the article and approved the submitted version.

## 11 Acknowledgments

The authors thank the Euro-BioImaging Infrastructure at Institute of Endotypes in Oncology, Metabolism, and Immunology (IEOMI), National Research Council (CNR), Naples, Italy.

## 12 Data Availability Statement

The raw data supporting the conclusions of this article will be made available by the authors, without undue reservation.

---

**Figure S1.**
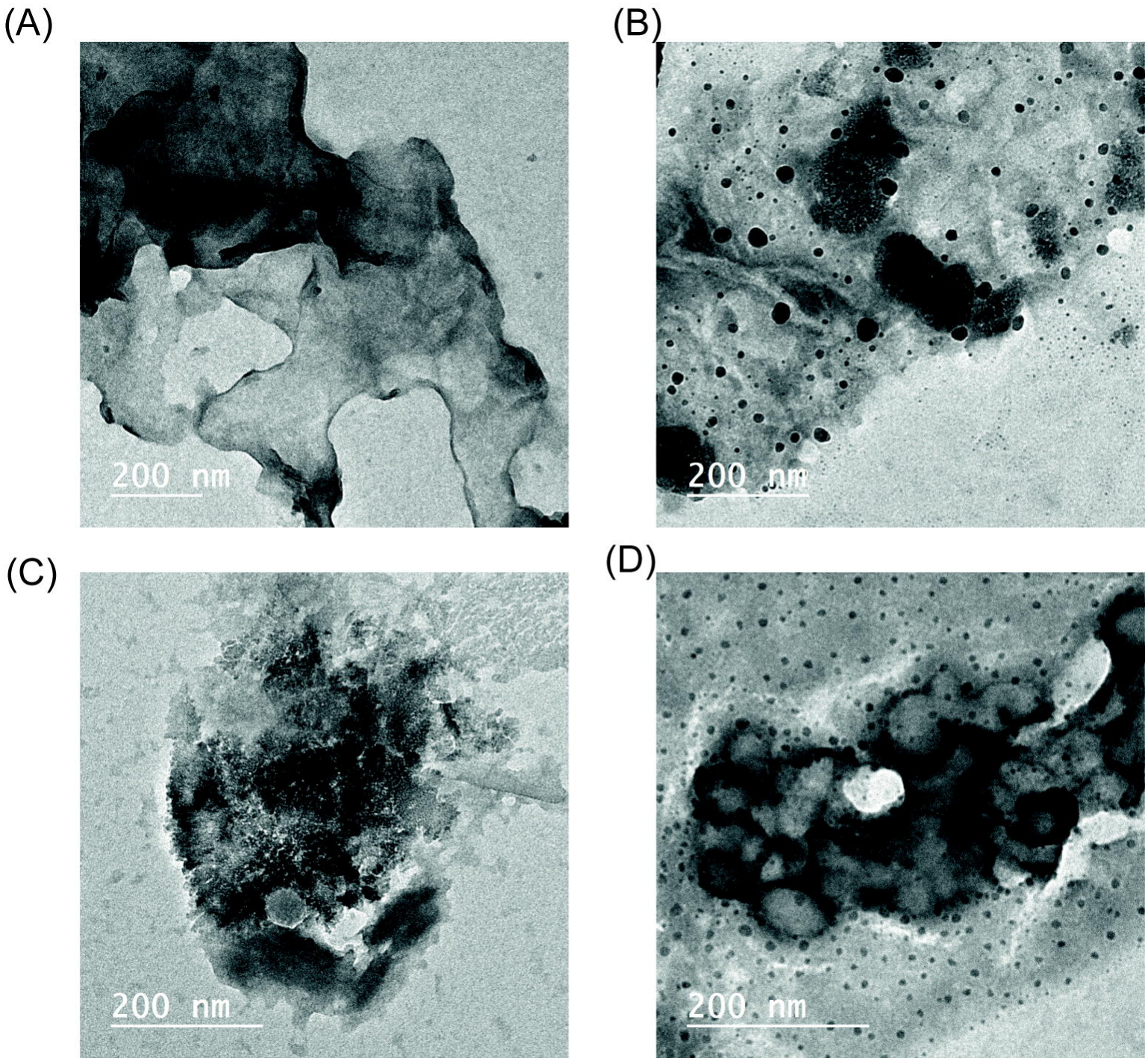
Representative TEM images of the pectin scaffold without SATC, (**A**) with SATC (100mg) loading, (**B**) with SATC (150 mg) loading (**C**) with SATC (200 mg) loading (**D**). Scale bar is 200 nm.

**Figure S2.**
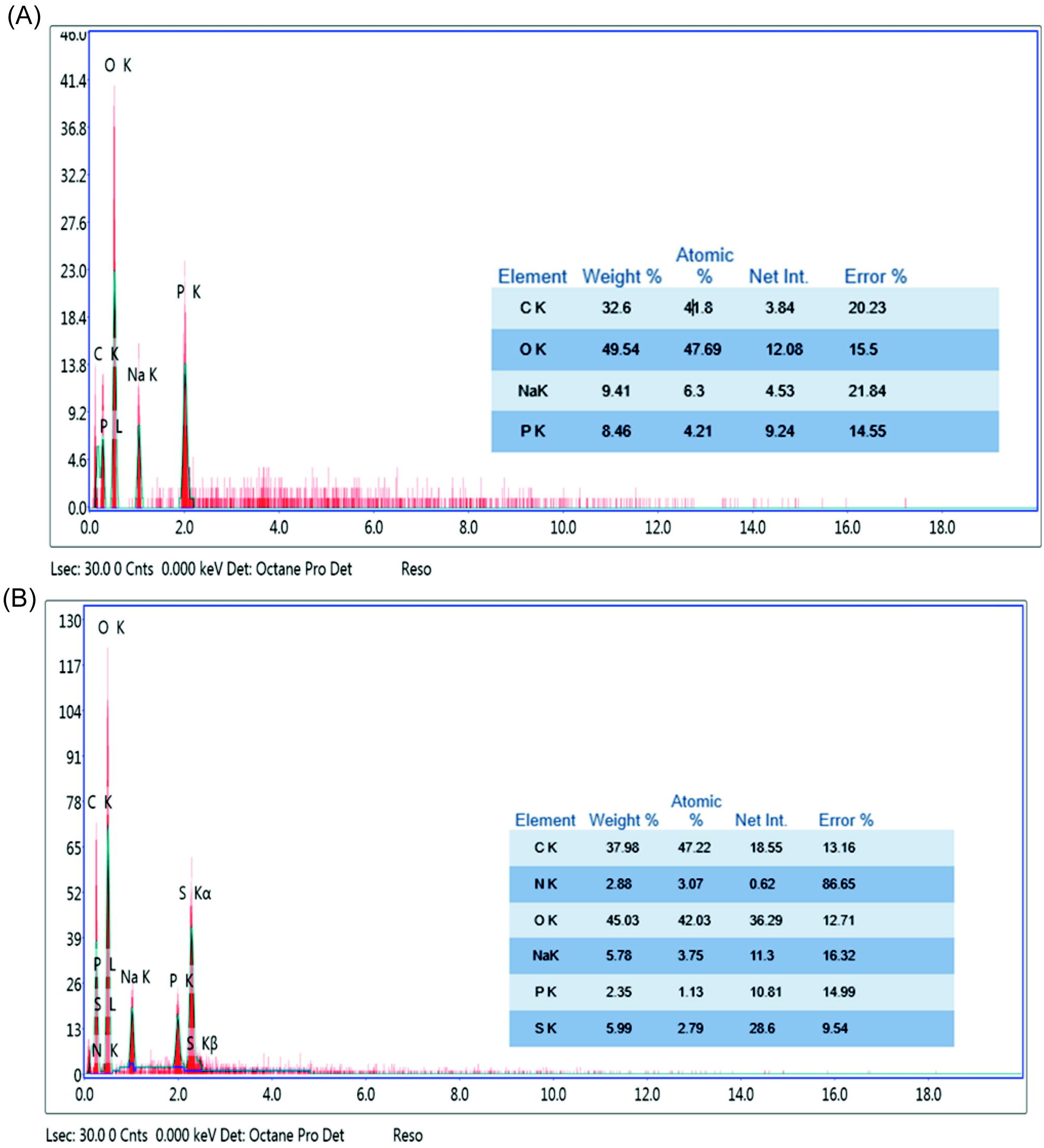
Elemental analysis using EDX for (**A**) pectin scaffold and (**B**) pectin scaffolds loaded with 200 mg of SATC.

**Figure S3.**
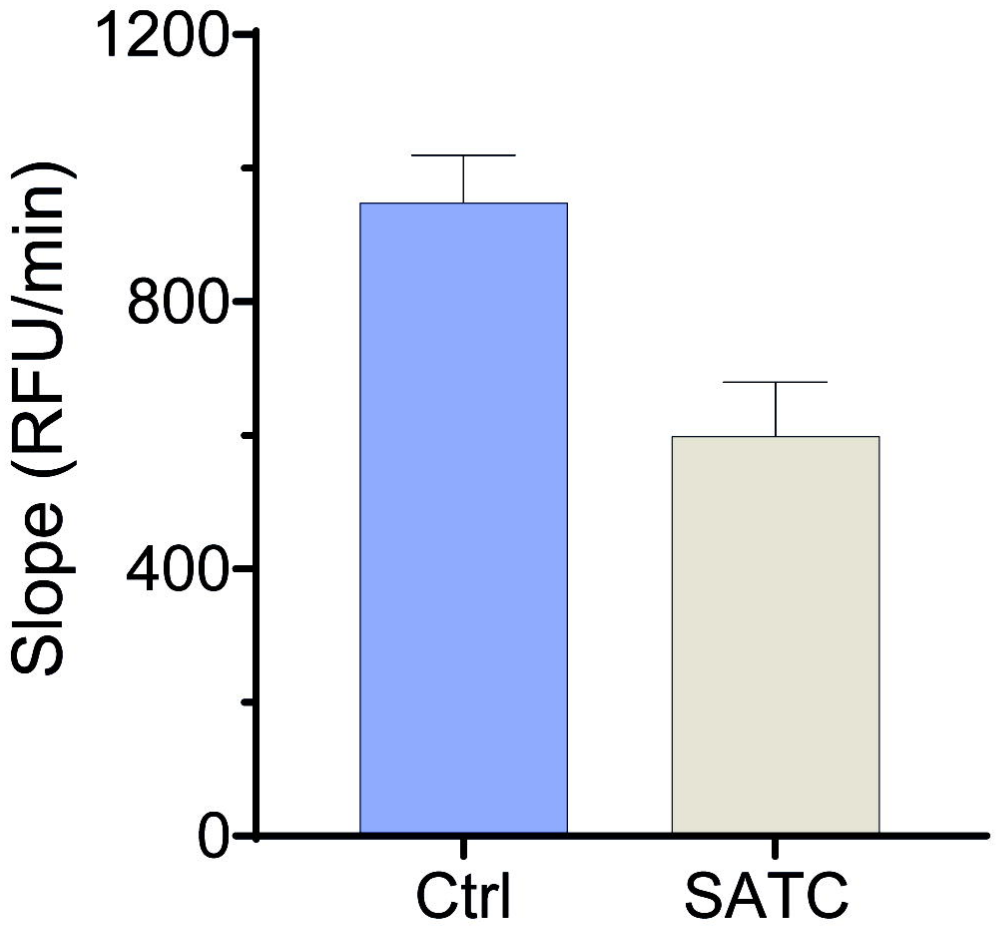
Aromatase activity was evaluated by monitoring the increase in fluorescence over time, and the reaction rate was estimated from the slope of the fluorescence-versus-time curve (10–50 min). The graph shows the mean slope (RFU/min) ± standard deviation (SD) for the DMSO-treated control (Ctrl) and SATC-treated samples (10 μM). A lower slope in the SATC-treated group indicates a reduced rate of fluorescence signal generation, consistent with a potential inhibitory effect on aromatase activity. Data are presented as mean ± SD of three independent experiments.

**Figure S4.**
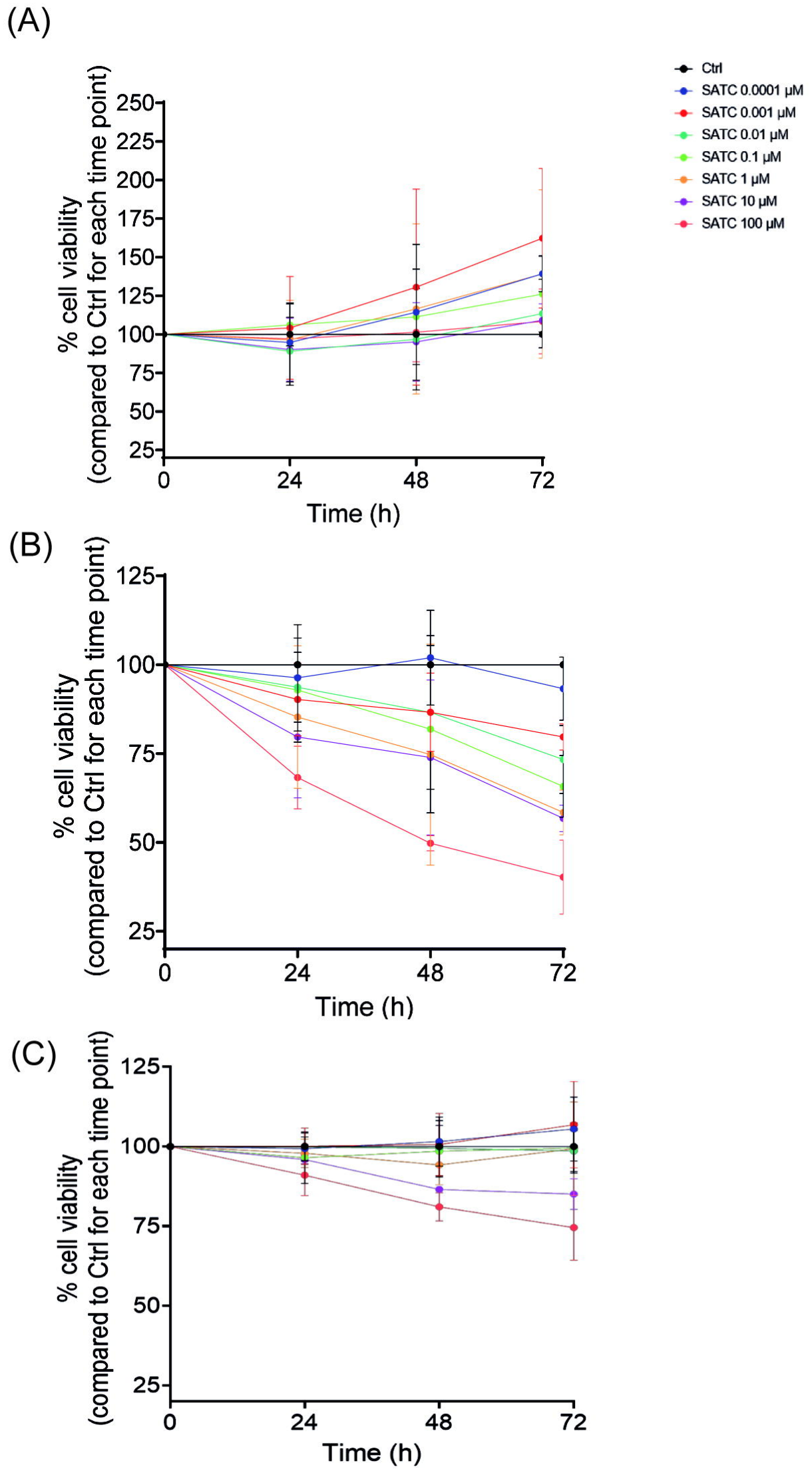
Cell viability of MCF-10A (**A**), MCF7 (**B**), and T-47D (**C**) cell lines was assessed after 24, 48, and 72 hours of treatment with increasing concentrations of SATC (ranging from 0.0001 to 100 μM) using MTT assays. Data are shown as mean ± SD of three independent experiments.

## References

Abdel Reheim, M.A.M., Abdel Hafiz, I.S., Reffat, H.M., Abdel Rady, H.S., Shehadi, I.A., Rashdan, H.R.M., et al. (2024). New 1,3-diphenyl-1H-pyrazol-5-ols as anti-methicillin resistant Staphylococcus aureus agents: Synthesis, antimicrobial evaluation and in silico studies. Heliyon 10(13). doi: 10.1016/j.heliyon.2024.e33160.

Abdulhak, A., Zedan, H.H., El-Mahallawy, H.A., Sayed, A.A., Mohamed, H.O., and Zafer, M.M. (2025). Multidrug-resistant Pseudomonas aeruginosa in immunocompromised cancer patients: epidemiology, antimicrobial resistance, and virulence factors. BMC Infectious Diseases 25(1). doi: 10.1186/s12879-025-11182-0.

Bocca, C., Ievolella, M., Autelli, R., Motta, M., Mosso, L., Torchio, B., et al. (2013). Expression of Cox-2 in human breast cancer cells as a critical determinant of epithelial-to-mesenchymal transition and invasiveness. Expert Opinion on Therapeutic Targets 18(2), 121–135. doi: 10.1517/14728222.2014.860447.

Cipriano, R., Miskimen, K.L.S., Bryson, B.L., Foy, C.R., Bartel, C.A., and Jackson, M.W. (2013). FAM83B-mediated activation of PI3K/AKT and MAPK signaling cooperates to promote epithelial cell transformation and resistance to targeted therapies. Oncotarget 4(5), 729–738. doi: 10.18632/oncotarget.1027.

Dixit, S.S., and Moorthy, G. (2026). Pectin in precision medicine for targeted delivery, gene therapy, and cancer immunomodulation: A review. International Journal of Biological Macromolecules 359. doi: 10.1016/j.ijbiomac.2026.151816.

El-Bendary, M.A., Abdelraof, M., Moharam, M.E., Elmahdy, E.M., and Allam, M.A. (2021). Potential of silver nanoparticles synthesized using low active mosquitocidal Lysinibacillus sphaericus as novel antimicrobial agents. Preparative Biochemistry & Biotechnology 51(9), 926–935. doi: 10.1080/10826068.2021.1875236.

Gallardo-Pineda, I., Volkow-Fernández, P., Velázquez-Acosta, C., Camiro-Zúñiga, A., Barajas-Silva, A., Mendoza-Ramírez, M.-J., et al. (2026). Impact of multidrug-resistant Pseudomonas aeruginosa bloodstream infections on mortality in oncology patients. The Journal of Infection in Developing Countries 20(04), 566–573. doi: 10.3855/jidc.22272.

Hanker, A.B., Sudhan, D.R., and Arteaga, C.L. (2020). Overcoming Endocrine Resistance in Breast Cancer. Cancer Cell 37(4), 496–513. doi: 10.1016/j.ccell.2020.03.009.

Harbeck, N., Penault-Llorca, F., Cortes, J., Gnant, M., Houssami, N., Poortmans, P., et al. (2019). Breast cancer. Nature Reviews Disease Primers 5(1). doi: 10.1038/s41572-019-0111-2.

Hazarika, P.K., Kalita, S., Mahanta, D., Gogoi, D., Das, B., and Sarma, D. (2026). Development of isoxazole tethered 1,2,3-triazoles and sulphonamide derivatives as potent anti-bacterial and anti-cancer agents. Bioorganic & Medicinal Chemistry Letters 138. doi: 10.1016/j.bmcl.2026.130681.

Huang, G., Solano, C.M., Melendez, J., Yu-Alfonzo, S., Boonhok, R., Min, H., et al. (2021). Discovery of fast-acting dual-stage antimalarial agents by profiling pyridylvinylquinoline chemical space via copper catalyzed azide-alkyne cycloadditions. European Journal of Medicinal Chemistry 209. doi: 10.1016/j.ejmech.2020.112889.

Ibrahim, A.O.A., Hassan, A., Mosallam, A.M., Khodairy, A., Rashdan, H.R.M., and Abdelmonsef, A.H. (2024). New quinazolin-2,4-dione derivatives incorporating acylthiourea, pyrazole and/or oxazole moieties as antibacterial agents via DNA gyrase inhibition. RSC Advances 14(24), 17158–17169. doi: 10.1039/d4ra02960g.

Kedir, W.M., Deresa, E.M., and Diriba, T.F. (2022). Pharmaceutical and drug delivery applications of pectin and its modified nanocomposites. Heliyon 8(9). doi: 10.1016/j.heliyon.2022.e10654.

Lasagna, A., Cambieri, P., Baldanti, F., Andreoni, M., Perrone, F., Pedrazzoli, P., and Silvestris, N. (2025). How Should We Manage the Impact of Antimicrobial Resistance in Patients With Cancer? An Oncological and Infectious Disease Specialist Point of View. JCO Oncology Practice 21(8), 1097–1105. doi: 10.1200/op-24-00935.

Maghraby, M.T.E., Mazyad Almutairi, T., Bräse, S., Salem, O.I.A., Youssif, B.G.M., and Sheha, M.M. (2023). New 1,2,3-Triazole/1,2,4-triazole Hybrids as Aromatase Inhibitors: Design, Synthesis, and Apoptotic Antiproliferative Activity. Molecules 28(20). doi: 10.3390/molecules28207092.

Ntim, O.K., Awere-Duodu, A., Osman, A.-H., and Donkor, E.S. (2025). Antimicrobial resistance of bacterial pathogens isolated from cancer patients: a systematic review and meta-analysis. BMC Infectious Diseases 25(1). doi: 10.1186/s12879-025-10481-w.

Prajapati, B.G., Uniyal, P., Gandhi, S.M., Rashid, S., Patel, S.R., and Kapoor, D.U. (2025). Harnessing pectin nanoparticles for targeted drug delivery in cancer therapy. Carbohydrate Polymers 364. doi: 10.1016/j.carbpol.2025.123815.

Rajabzadeh-Khosroshahi, M., Khoshfetrat, A.B., and Salami-Kalajahi, M. (2025). A review on pectin-based nanostructures for drug and gene delivery systems. International Journal of Biological Macromolecules 304. doi: 10.1016/j.ijbiomac.2025.140932.

Rashdan, H.R.M., Abdelrahman, M.T., De Luca, A.C., and Mangini, M. (2024). Towards a New Generation of Hormone Therapies: Design, Synthesis and Biological Evaluation of Novel 1,2,3-Triazoles as Estrogen-Positive Breast Cancer Therapeutics and Non-Steroidal Aromatase Inhibitors. Pharmaceuticals 17(1). doi: 10.3390/ph17010088.

Sharma, M., Gandhi, A., and Sharma, K. (2026). Triazole-based inhibitors for breast cancer: biological activity, SAR and synthetic strategies. Molecular Diversity 30(5), 6799–6845. doi: 10.1007/s11030-026-11583-6.

Siegel, R.L., Giaquinto, A.N., and Jemal, A. (2024). Cancer statistics, 2024. CA: A Cancer Journal for Clinicians 74(1), 12–49. doi: 10.3322/caac.21820.

Sroor, F.M., El-Sayed, A.F., and Abdelraof, M. (2024). Design, synthesis, structure elucidation, antimicrobial, molecular docking, and SAR studies of novel urea derivatives bearing tricyclic aromatic hydrocarbon rings. Archiv der Pharmazie 357(6). doi: 10.1002/ardp.202300738.

Thirupataiah, B., Mounika, G., Reddy, G.S., Kumar, J.S., Hossain, K.A., Medishetti, R., et al. (2021). PdCl2-catalyzed synthesis of a new class of isocoumarin derivatives containing aminosulfonyl / aminocarboxamide moiety: First identification of a isocoumarin based PDE4 inhibitor. European Journal of Medicinal Chemistry 221. doi: 10.1016/j.ejmech.2021.113514.

Tian, G., Song, Q., Liu, Z., Guo, J., Cao, S., and Long, S. (2023). Recent advances in 1,2,3- and 1,2,4-triazole hybrids as antimicrobials and their SAR: A critical review. European Journal of Medicinal Chemistry 259. doi: 10.1016/j.ejmech.2023.115603.

Vorasin, O., Momphanao, K., Katrun, P., Kuhakarn, C., and Jiarpinitnun, C. (2022). Antibacterial activity evaluation of vinyl sulfones against global predominant methicillin-resistant Staphylococcus aureus USA300. Bioorganic & Medicinal Chemistry Letters 63. doi: 10.1016/j.bmcl.2022.128652.

Zhao, C., Liu, Y., and Cui, Z. (2024). Recent development of azole–sulfonamide hybrids with the anticancer potential. Future Medicinal Chemistry 16(12), 1267–1281. doi: 10.1080/17568919.2024.2351291.

